# GEDI reveals contrasting post-fire structural recovery across canopy layers and climate gradients in western US evergreen forests

**DOI:** 10.64898/2026.12.28.777174

**Authors:** Ved N. Bhoot, Marcos Longo, Jennifer Holm, Angela Rigden, Robinson Negron-Juarez

**Affiliations:** Department of Earth System Science, University of California, Irvine, CA, USA; Division of Numerical Modelling of the Earth System, General Coordination of Earth Sciences, National Institute for Space Research, Cachoeira Paulista, Brazil; Lawrence Berkeley National Laboratory, Berkeley, CA, USA

**Keywords:** wildfires, regrowth, western US evergreen forests, GEDI

## Abstract

Wildfire burned area across the evergreen forests of California, Oregon, and Washington has rapidly increased over recent decades, raising concerns about persistent changes in forest structure, carbon storage, and habitats. Passive optical sensor-based satellites are widely used to assess forest recovery, but they provide limited information on the full vertical structure of vegetation. Here we use NASA’s Global Ecosystem Dynamics Investigation (GEDI) spaceborne lidar and statistically matched unburned forests as controls to track how canopy cover, height, and vertical complexity recover for up to 38 years after fire, across gradients of wildfire severity and climate. We compare our results to an established passive optical sensor-based tree canopy cover product (optical TCC) and find optical TCC and GEDI lower-canopy cover (0-10 m) approached values of matched unburned forests within 31-38 years across ordinal wildfire severity classes. In contrast, GEDI upper-canopy cover (>10 m) remained below reference values over the entire post-fire period across all severity classes, contributing to persistent deficits in full-canopy cover. Canopy height and vertical complexity also generally remained below reference values, with larger deficits following more severe wildfires. In the most severely burned forests, canopy height was still 10.5 m lower at 36-38 years. We also show that both canopy height and vertical complexity separated more clearly with summer temperature than with precipitation, with cooler forests exhibiting larger persistent deficits through most of the post-fire trajectory. By resolving forest structure vertically, our findings demonstrate that apparent recovery of canopy cover can mask persistent losses in forest height and vertical complexity nearly four decades after wildfire.

## 1. Introduction

Large and severe wildfire seasons throughout the western US, including California, Oregon, and Washington, are exacerbating vegetation cover change [1–5]. The combination of these fires and climate change may make evergreen conifer-dominated forests more susceptible to regeneration failure, risking shifts to smaller, less carbon-dense vegetation such as shrubs [6,7]. Warmer springs and summers and earlier snowmelt are linked to longer fire seasons [8], and fuel drying from anthropogenic climate change nearly doubled forest area burned during 1984-2015 [9]. Historical fire exclusion also contributed to fuel accumulation, more shade-tolerant, fire-sensitive tree species, and greater vertical fuel continuity in many western US forests [10–12], which can intensify wildfire behavior, particularly in dry, frequent-fire forests [10,13]. Forest structure is also closely linked to carbon storage and habitat characteristics that support biodiversity [14–18]. As the lower canopy regrows, shrubs and ladder fuels may increase fire severity [13,19,20]. Vertical complexity supports a variety of organisms [14,21,22], while tall, closed-canopy forests can moderate understory temperature [23,24] and wind [24]. Thus, tracking post-fire changes in forest structure can improve our understanding of subsequent fire behavior, habitat quality, and microclimates.

Much post-fire recovery research so far uses field-based observations or passive optical remote sensing such as Landsat [4,25–27]. Field-based studies provide valuable insights on forest dynamics [28,29], but they are often limited to local scales with infrequent measurements. Passive optical satellite observations allow recovery to be assessed over large spatial and temporal scales [27], and commonly track functional and extent-based changes [4,25–27,30]. However, for structural characteristics, these sensors mainly capture horizontal canopy closure and provide limited information about vertical canopy structure and complexity [25,31].

NASA’s Global Ecosystem Dynamics Investigation (GEDI) spaceborne lidar measures the full vertical structure of these forests across large spatial areas [32], and has been used to map forest structural diversity in the western US [33]. Previous GEDI studies of western US wildfires found that aboveground biomass recovery in evergreen forests depended on fire severity and region [34], and that forest structure declined most where pre-fire fuel loads were high across 34 Californian wildfires [31]. In 42 Californian wildfires, ladder fuels predicted severity more consistently than canopy volumes [13], and fuel connectivity and fire weather mattered more than local fuels [35].

Here we measure how the full vertical structure of western US evergreen forests recovers after fire, using GEDI, a chronosequence approach, and high-quality statistically matched controls. We assess three core questions: (1) how does wildfire severity influence the distribution of structural characteristics early post-fire, (2) how do recovery trajectories vary with fire severity, and (3) how does recovery vary with climate? We also compare our results with an established passive optical sensor-based product and quantify how burned area and severity changed over the record. The resulting layer-resolved trajectories also provide observational targets for evaluating vegetation demographic models (VDMs), whose post-fire vertical structure is otherwise difficult to assess.

## 2. Methods

### 2.1 Study domain

Our study domain is the evergreen forests of California, Oregon, and Washington on slopes below 20° to avoid GEDI ground return bias [13,33] (figure 1), defined with the National Land Cover Database (NLCD) Collection 1.2 [36] and NASADEM [37], respectively. We compare forests that burned once since 1985 with those unburned when GEDI observed them, and exclude reburned forests to simplify our recovery analysis.

**Figure 1.**
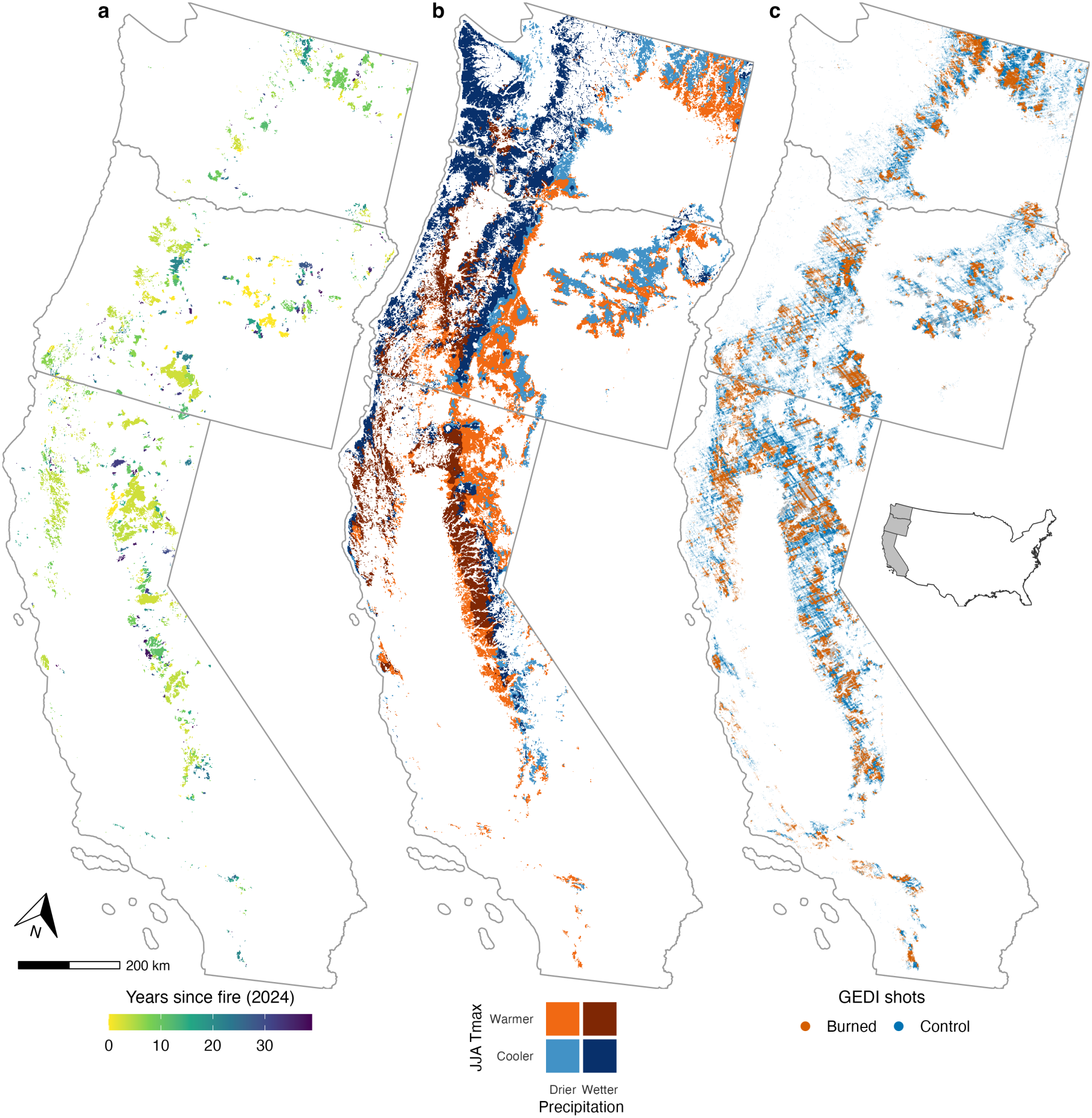
California, Oregon, and Washington study area highlighting (a) years since the most recent fire as of 2024 for burned pixels, (b) bivariate climate zones split at the medians of annual precipitation (1,106 mm yr^−1^) and mean June-August maximum temperature (JJA T_max_, 24.6 °C), and (c) matched GEDI shots, broken up by burned and control shots, with burned areas beneath them in gray. All panels are limited to pixels classified as evergreen forest in at least one year from 1985-2024 on slopes below 20°.

### 2.2 GEDI

We use GEDI L2A and L2B version 3 [38,39] from 2019 to 2024 to track forest height (as relative height at 95% of returned energy in meters, RH95), canopy cover (CC) as a measure of horizontal closure (m^2^ m^−2^), and foliage height diversity (FHD) as a measure of vertical complexity (unitless). Supplementary Text S1 describes our quality filtering.

We track CC for the full profile (CC_full_), the lower canopy (0-10 m, CC_lower_), and the upper canopy (>10 m, CC_upper_). The 0-10 m stratum matches that used for GEDI-derived ladder and low-stature fuel metrics in California wildfires [13,31] (Supplementary Text S1). GEDI reports CC cumulatively from the top of the canopy down, as one minus the product of gap probabilities of each vertical section (i.e. the proportion of laser energy that passes through canopy gaps) [38,40]. CC_full_ is the value at the ground and CC_upper_ the value at 10 m, while CC_lower_ is the share of the energy reaching 10 m that is intercepted below it (Eq. 1).

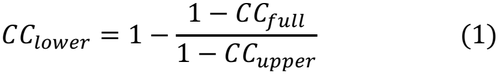

### 2.3 Fire perimeters, severity, evergreen forests, and climate zone

We use Monitoring Trends in Burn Severity (MTBS) wildfire perimeters to calculate years since fire for once-burned evergreen forests (figure 1a) [41]. We require burned observations and their controls to be evergreen forest in NLCD the year before fire. Because MTBS burn severity classes are relative to a given fire [42], we instead use an event-independent and continuous metric of severity, relative tree canopy cover loss (TCCL_rel_, Eq. 2), following a relative tree cover loss approach [43] and using the United States Forest Service’s science tree canopy cover (TCC) product version 2025-6 one year before (TCC_pre_) and one year after (TCC_post_) [44]. TCCL_rel_ also has minimal linear association with pre-fire TCC magnitude (R^2^ ≈ 0). We divide TCCL_rel_ into four ordinal burn-severity categories (≤25%, 25-50%, 50-75%, and >75%).

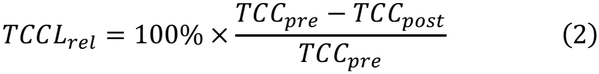

To assign climate zones to observations, we use Parameter-elevation Regressions on Independent Slopes Model (PRISM) normals of annual precipitation (PPT) and mean June-August maximum monthly temperature (JJA T_max_) from 1991 to 2020 [45]. We classify climate zone (cooler-wetter, cooler-drier, warmer-wetter, and warmer-drier) by the median of JJA T_max_ and PPT normals of pixels which were evergreen forest in at least one NLCD year from 1985-2024 and on slopes <20° in NASADEM [37] (figure 1b).

We calculate burned area and mean TCCL_rel_ for each fire year from 1986 to 2023 over all burned pixels of the domain, reburns included, and fit ordinary least squares trends. We report burned area trends as a fold change per decade (log-transformed) for the whole domain and in 10^3^ ha yr^−1^ (untransformed) for climate zones.

### 2.4 Matching burned shots to unburned control shots

We match each burned GEDI shot to one unburned control shot from the same ecoregion and GEDI year in two steps [46,47] (Supplementary Text S2). Propensity score calipers first retain potential controls with a similar estimated probability of burning, and then Mahalanobis distance narrows them to the most similar control shot. Both use the same seven covariates of NASADEM elevation, slope, northness, and eastness, PRISM normals of PPT and JJA T_max_, and TCC one year before fire (same year for controls). We retain 979,990 matched burned shots (827,339 unique controls) from 1,158 wildfires (figures 1c, s1, and s2). After matching and standardization (Supplementary Text S3), every covariate’s absolute standardized mean difference (a balance measure, separate from our standardization) is at most 0.09, well within the 0.25 guideline for acceptable balance [46] and below the stricter 0.1 threshold [48,49], so no pairs are excluded (figure s3). We report the structural deficit of each GEDI metric and same-year optical TCC as burned minus control, where negative values indicate a burned forest is below its matched control, and recovery is a return to zero. We judge recovery by the mean deficit and report its uncertainty (Methods 2.5). Controls stand in for burned forest given no fire, but stand age, species composition, pre-fire structure beyond TCC, management history, insect and drought mortality, and fires not mapped as MTBS wildfires are not incorporated and remain a limitation. We conduct a sensitivity analysis to assess reuse of controls (Supplementary Text S4) and find reuse only changes mean deficits by 0.12 m for RH95 and by less than 0.01 for the other metrics on average (table s1).

### 2.5 Recovery through distribution-based approaches

GEDI observations begin in 2019, and because the sensor samples rather than scans wall-to-wall, we cannot track the same point over time. We therefore compare populations of burned shots with matched unburned controls and infer recovery from a chronosequence of years since fire. Because the mix of climate zones differs among severity categories and years since fire bins, and the mix of severities among climate zones, we standardize both distributions and trajectories to study-area proportions, with severity results standardized for climate zone and climate zone results for severity (Supplementary Text S3).

We first compare burned and control shot distributions in the first 5 years post-fire using Gaussian kernel density estimators (KDE) and empirical cumulative distribution functions (eCDF). To avoid reporting noise, we only report KDE modes with a prominence greater than 5% of the tallest peak (Supplementary Text S3). Next, we calculate mean deficits for each 5-year bin of years since fire, with 95% confidence intervals (CIs) from 1,000 replicates of a Poisson bootstrap clustered by fire. We include the Kish effective sample size for fires behind each mean [50] (Supplementary Text S3 and figure s4). As an ancillary measure, we track structural heterogeneity, or the spread of structural traits, as the within-fire standard deviation of burned shots minus that of their controls, using the same standardization and bootstrap.

## 3. Results

### 3.1 Trends in burned area and severity

Burned area for evergreen forests on slopes below 20° across the study domain doubled per decade on average (2.07 fold, 95% CI [1.42, 3.03], p < 0.01), and years with a larger burned area also burned more severely (R^2^ = 0.24, p < 0.01) (figure 2e). However, severity increased significantly only in the warmer-wetter climate zone (0.42% yr^−1^, p < 0.05) (figure 2a-d).

**Figure 2.**
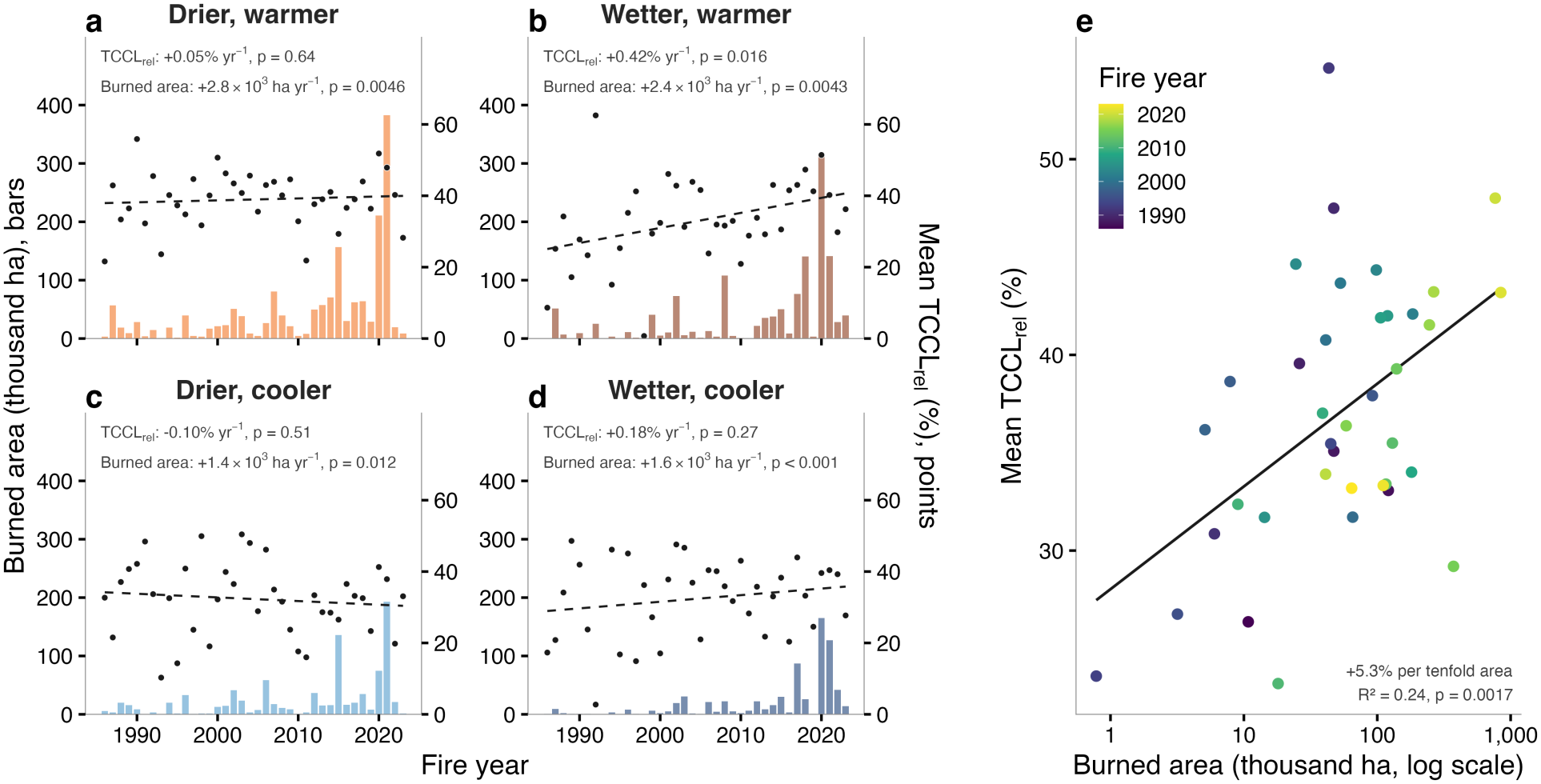
Time series of burned area (bars) and mean relative tree canopy cover loss (TCCL_rel_, points), with the linear regression of TCCL_rel_ dashed, from 1986-2023 for climate zones which were (a) warmer-drier, (b) warmer-wetter, (c) cooler-drier, and (d) cooler-wetter. (e) Log-linear relationship between total burned area and mean TCCL_rel_, color coded by fire year.

### 3.2 Early post-fire impact on forest structure

Fires markedly alter forest structure within 5 years, reducing optical TCC and GEDI full, upper, and lower canopy cover (CC_full_, CC_upper_, and CC_lower_) at every severity, and height (RH95) and vertical complexity (FHD) at TCCL_rel_ >25% (at ≤25%, RH95 is 1.0 m above controls), with larger reductions as severity increases (figures 3a-f and 4a-f). Control distributions are similar between severity levels, particularly for CC_lower_, RH95, and FHD (figures 3 and s5). Controls are bimodal for CC_full_ and optical TCC, with two modes at 0.92 and 0.32-0.37, and 0.80 and 0.48-0.50, respectively (figure 3a,d). Post-fire, the mode at higher CC_full_ values becomes less pronounced, while the mode at lower CC_full_ values shifts toward zero and becomes more pronounced with increasing fire severity (figure 3a). In contrast, burned optical TCC is predominantly unimodal with modes ranging from 0.06 for TCCL_rel_ >75% to 0.47 for TCCL_rel_ ≤25% (figure 3d). RH95 is unimodal for control shots, with modes of 17-20 m across severities, but bimodal for burned shots at TCCL_rel_ ≤25% (modes 20.5 m and 3.6 m) and 25-50% (18.1 m and 3.6 m) (figure 3c). FHD is unimodal for both, with modes across severities of 3.1 for control and 1.8-3.2 for burned shots (figure 3f). Burned eCDFs separate in order of severity for all metrics, shifting further toward low values the more severe the fire (for example, the median CC_upper_ falls from 0.27 at TCCL_rel_ ≤25% to 0.001 at TCCL_rel_ >75%) (figure s5a-f). Across severities, CC_lower_ modes range from 0.14-0.16 for controls and 0.02-0.09 for the burned distribution. Its eCDFs suggest impact saturation at severity levels above 50% TCCL_rel_, as the interquartile ranges are similar between 50-75% TCCL_rel_ [0.05, 0.24] and >75% TCCL_rel_ [0.04, 0.21] (figure s5e). This is less pronounced for CC_upper_ ([0.00, 0.17] for 50-75% and [0.00, 0.08] for >75%), though for >75% over half the distribution indicates little to no upper canopy material is sustained (figure s5b).

**Figure 3.**
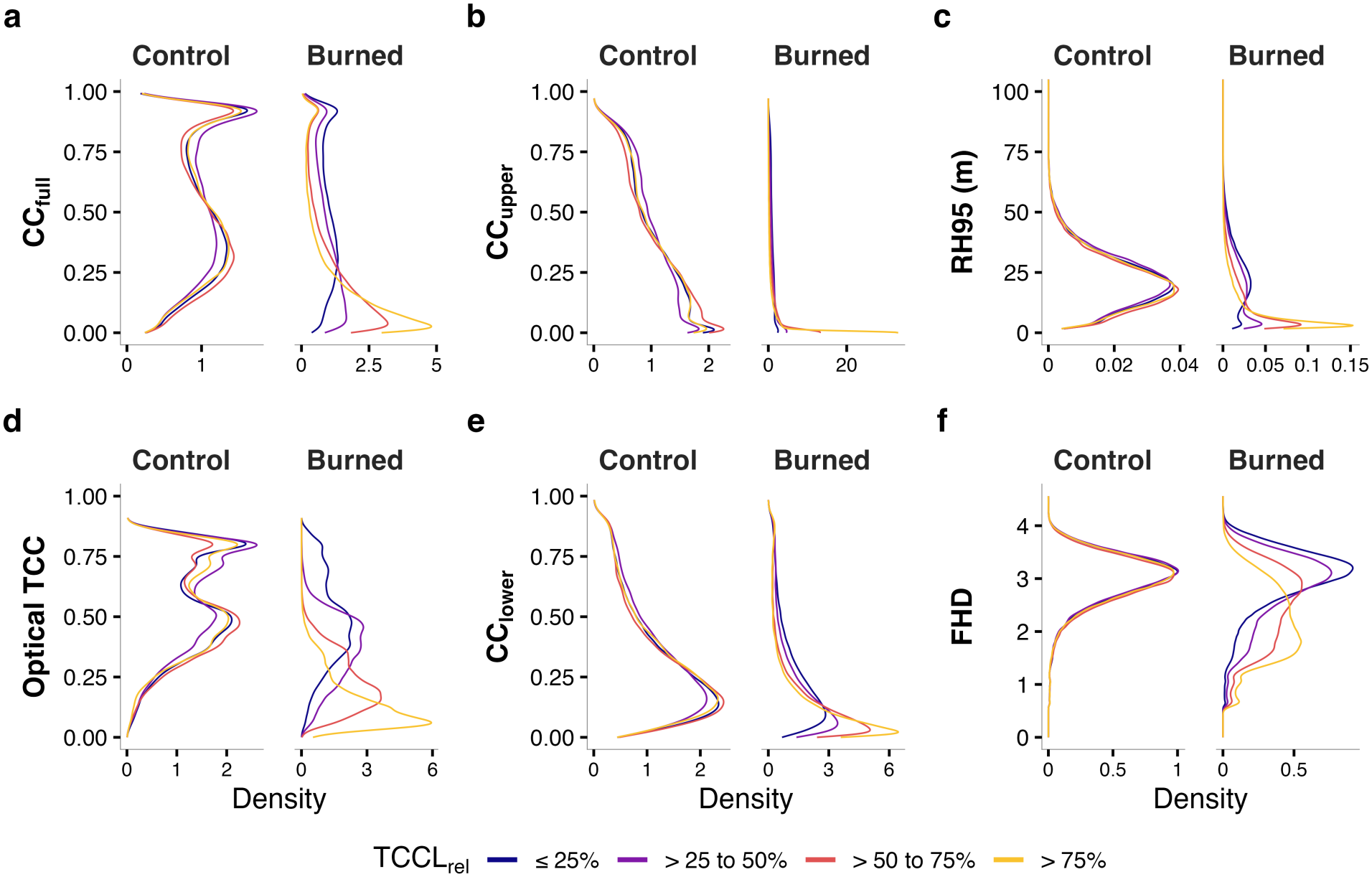
Kernel density estimates for control and burned GEDI shots for years since fire 1-5, separated by four ordinal relative tree canopy cover loss (TCCL_rel_) severity categories, for (a) GEDI full vertical cumulative canopy cover (CC_full_), (b) GEDI upper canopy cover (CC_upper_, >10 m), (c) GEDI relative height 95 (RH95), (d) USFS Science optical satellite-based tree canopy cover (optical TCC), (e) GEDI lower canopy cover (CC_lower_, 0-10 m), and (f) GEDI foliage height diversity (FHD). Horizontal scales differ between control and burned panels.

**Figure 4.**
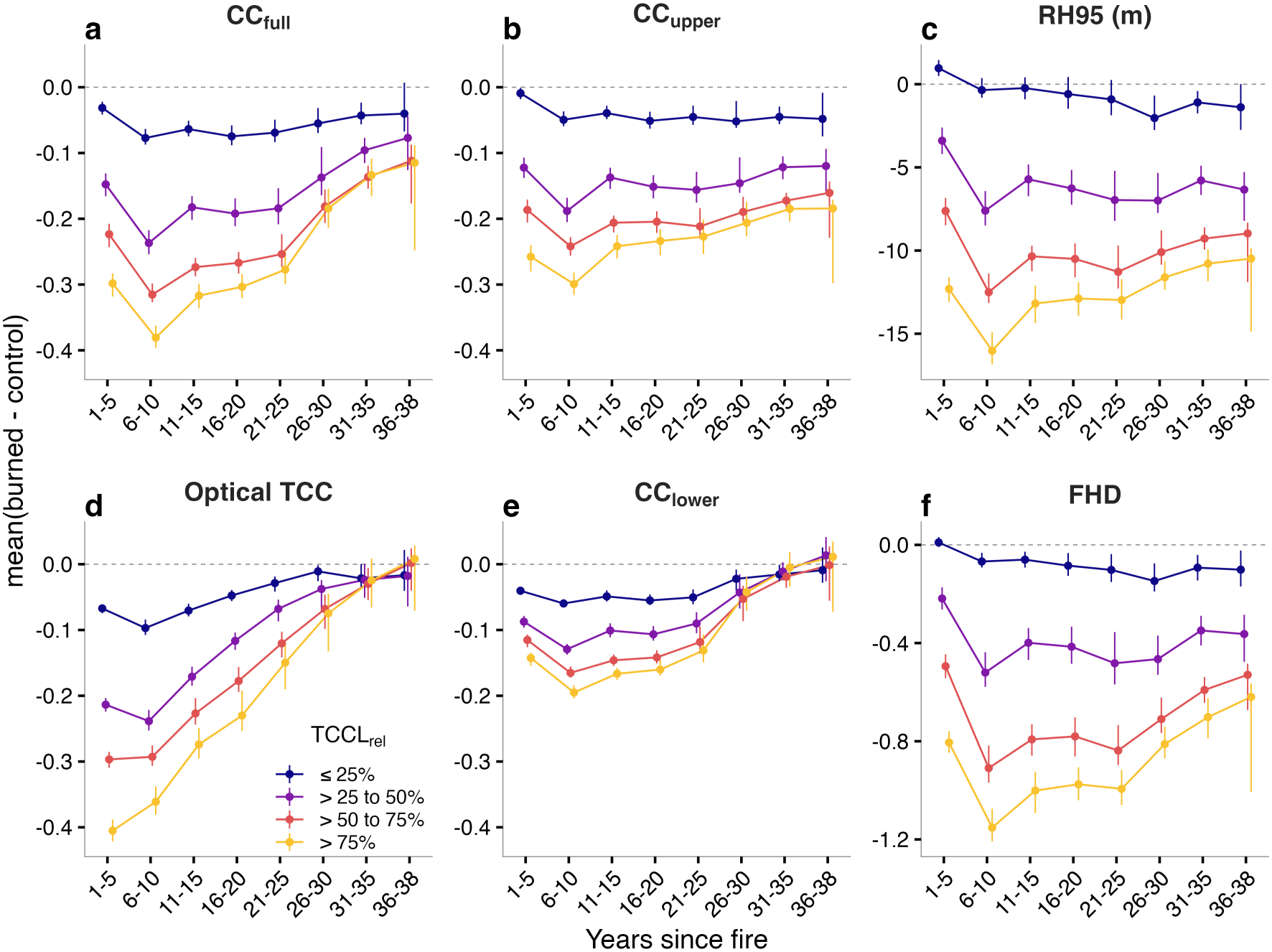
Chronosequence recovery trajectories separated by four ordinal relative tree canopy cover loss (TCCL_rel_) severity categories, where the x axis is years since fire in bins of 5 years, except for 36-38 due to data constraints, for (a) GEDI full vertical cumulative canopy cover (CC_full_), (b) GEDI upper canopy cover (CC_upper_, >10 m), (c) GEDI relative height 95 (RH95), (d) USFS Science optical satellite-based tree canopy cover (optical TCC), (e) GEDI lower canopy cover (CC_lower_, 0-10 m), and (f) GEDI foliage height diversity (FHD). Points represent the mean difference between burned and control observations, with uncertainty estimated using 95% confidence intervals of cluster-based Poisson bootstrap replicates.

### 3.3 Fire severity structural recovery trajectories

At TCCL_rel_ >25%, deficits in all six metrics increase with fire severity through 21-25 years since fire and are largest within the first 10 years (figure 4a-f). Post-fire GEDI CC deficits increase through 6-10 years since fire and then shrink, except for CC_upper_ at TCCL_rel_ ≤25%, which changes little afterwards (figure 4a,b,e). At 6-10 years since fire, CC_upper_ deficits exceed CC_lower_ deficits (ratios > 1) except for ≤25% TCCL_rel_ (ratio of 0.8) (figure 4b,e). By 36-38 years after fire, CC_lower_ recovers to near zero deficit at every severity ([−0.01, 0.01]), whereas CC_upper_ does not at any severity ([−0.18, −0.05]) (figure 4b,e). The lack of upper-canopy recovery carries over to CC_full_, whose deficits shrink faster than those of CC_upper_ but are sustained at 36-38 years after fire ([−0.11, −0.04]), though for TCCL_rel_ ≤25% the 95% CI just includes zero (upper bound 0.007) (figure 4a).

In the first decade after fire, optical TCC deficits are closer to CC_full_ deficits but become more similar to CC_lower_ deficits later, also recovering to near zero by 36-38 years at every severity (figure 4a,d,e). At 1-5 years, they are greater than all GEDI CC deficits at every severity but closest to CC_full_ except at TCCL_rel_ ≤25% (figure 4a,b,d,e).

Like GEDI CC metrics, deficits in RH95 and FHD peak at 6-10 years since fire and then start to shrink, except at TCCL_rel_ ≤25% where they are the greatest at 26-30 years since fire (figure 4c,f). By 36-38 years since fire, RH95 and FHD deficits persist at TCCL_rel_ >25%, while at TCCL_rel_ ≤25% the remaining deficits (1.4 m and 0.10) have upper 95% CI bounds near zero (0.0 m and −0.02, respectively; figure 4c,f). At TCCL_rel_ ≤25%, the greatest deficits in RH95 and FHD (2.0 m and 0.15, respectively) are small relative to control shot modes (19.5 m and 3.13, respectively) (figure 3c,f), suggesting minimal changes in post-fire forest height and vertical complexity. At higher severity levels, impacts on RH95 and FHD are more pronounced, and recovery is slower than for CC_lower_ and CC_full_. For example, at TCCL_rel_ >75%, RH95 and FHD are still 10.5 m and 0.62 below controls by 36-38 years, having closed 35% and 46% of their greatest deficits, compared to 70%, 38%, and 106% for CC_full_, CC_upper_, and CC_lower_, respectively (figure 4a-c,e,f).

### 3.4 Climate zone structural recovery trajectories

Differences among climate zones are small in the first 10 years after fire, peak between 11 and 30 years, and are smaller by 36-38 years (figure 5a-f). RH95 and FHD recovery trajectories vary more strongly with temperature than with precipitation. Averaged across years since fire, deficits in cooler forests exceed those in warmer forests by 1.7 m for RH95 (95% CI [1.1, 2.6]) and 0.17 for FHD ([0.13, 0.23]). Deficits in wetter forests exceed those in drier forests by 0.9 m for RH95 ([0.1, 1.8]), with no detectable difference for FHD ([−0.07, 0.05]; Supplementary Text S3). After 6-10 years post-fire, cooler forests have larger mean deficits than warmer forests in every bin for FHD and in most bins for RH95 (figure 5c,f). The same holds relative to control height, as RH95 deficits average 40% of control RH95 in cooler forests and 28% in warmer forests. Warmer-wetter forests have the smallest FHD deficits through most of the trajectory (figure 5f). For RH95, warmer-drier forests have the lowest mean deficit from 11-15 years on ([−6.4, −4.3] m), 0.5-3.2 m less than in warmer-wetter forests (figure 5c).

**Figure 5.**
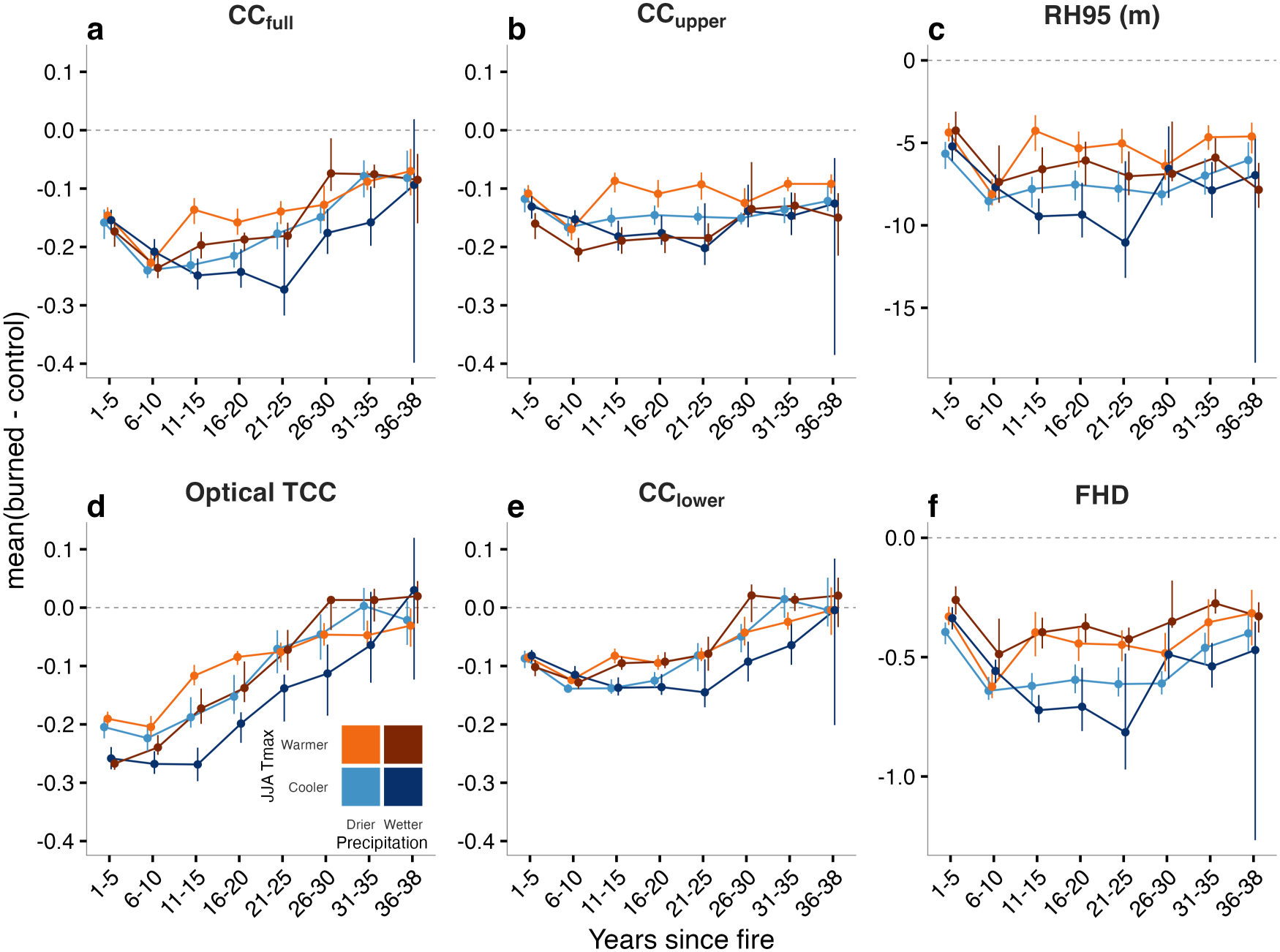
Chronosequence recovery trajectories separated by four bivariate climate zones, where the x axis is years since fire in bins of 5 years, except for 36-38 due to data constraints, for (a) GEDI full vertical cumulative canopy cover (CC_full_), (b) GEDI upper canopy cover (CC_upper_, >10 m), (c) GEDI relative height 95 (RH95), (d) USFS Science optical satellite-based tree canopy cover (optical TCC), (e) GEDI lower canopy cover (CC_lower_, 0-10 m), and (f) GEDI foliage height diversity (FHD). Points represent the mean difference between burned and control observations, with uncertainty estimated using 95% confidence intervals of cluster-based Poisson bootstrap replicates.

For GEDI CC, which climate variable separates the zones depends on the canopy layer. The deficit of each GEDI CC metric increases until at least 6-10 years after fire in every climate zone (figure 5a,b,e). CC_upper_ deficits from 11-25 years since fire are greatest for wetter forests regardless of JJA T_max_ (figure 5b), whereas CC_lower_ deficits from 11-20 years are greatest for cooler forests regardless of PPT (figure 5e). Averaged across years since fire, CC_upper_ deficits are larger in wetter than in drier forests by 0.04 (95% CI [0.02, 0.06]), and CC_lower_ deficits are larger in cooler than in warmer forests by 0.03 ([0.01, 0.04]), with no detectable difference for the other climate variable ([−0.001, 0.03] and [−0.01, 0.02]; Supplementary Text S3). CC_full_ deficits are greatest in cooler-wetter forests from 11-15 years on, though their 95% CI overlaps that of warmer-wetter forests in several bins (figure 5a). As with severity, optical TCC is closest to CC_full_ for the first 10 years and follows CC_lower_ later. By 36-38 years, its 95% CI includes zero in every zone except, narrowly, warmer-drier forests (figure 5a,d,e).

### 3.5 Structural heterogeneity recovery trajectories

Fire also shifts structural heterogeneity, but the direction depends on the metric (figure s6a-f). Burned forests are on average less heterogeneous than their controls in CC_upper_, particularly after more severe fires (figure s6b), and in RH95 at TCCL_rel_ >25% for most of the post-fire period (figure s6c). In contrast, they are more heterogeneous in FHD at every severity through 11-15 years since fire (figure s6f). However, about a third of all 95% CIs include zero, though none for CC_upper_. GEDI CC heterogeneity decreases with severity from 6-10 to 21-25 years since fire, but because CC is bounded between 0 and 1, a lower mean can by itself reduce the standard deviation.

## 4. Discussion

Our results for California, Oregon, and Washington evergreen forests show that high-severity fires’ impacts on most structural metrics last through the end of our 38-year record. The only exception among the GEDI metrics is lower-canopy cover, which recovers within the analyzed post-fire period. Recovery also differs by climate zone, with summer maximum temperature separating RH95 and FHD better than precipitation, while for GEDI CC it depends on the canopy layer. Together, our results indicate that post-fire recovery takes longer than can be inferred from passive optical satellites alone. This highlights the need for sensors such as GEDI that resolve forests’ full vertical structure, particularly in warmer-wetter forests, where fire severity is increasing.

### 4.1 Vertically resolved structural post-fire recovery

We show GEDI CC recovery is faster in the lower canopy than in the upper canopy (figure 4b,e). The lower canopy, where ladder fuels develop, can gain cover from lateral expansion of stems and leaves from any new growth, whereas the upper canopy only gains cover from surviving trees or once regrowth passes 10 m in height. Similarly, in the Amazon, GEDI plant area index (like CC, derived from gap probability) has the fastest recovery rates at lower vertical sections [51]. Severity clearly influences the CC_lower_ deficit early post-fire but not how long it lasts (figure 4e).

FHD and RH95 deficits shrink little for over two decades after fire in most climate zones (figure 5c,f). In wetter and cooler forests, RH95 deficits may be larger because species have fewer fire-resistant traits [52]. Slow structural change also appears in airborne lidar of burned mixed-conifer forests in northeastern Washington, with and without post-fire treatment, where many aspects of structure differed little between 2 and 32 years after fire [53]. In Mediterranean pine forests, vegetation cover had recovered 26 years after fire but mean height had not [54], in line with our faster recovery of CC_full_ than of RH95. In the Amazon, GEDI canopy height (RH98) and FHD show no significant recovery over the first two decades post-fire [51]. Conversely, FHD recovers quickly in Democratic Republic of Congo forests for about two decades after deforestation and more slowly afterwards [55]. Beyond differences in plant species and disturbance type, the slow FHD recovery in our domain may be due to a combination of climate constraints and competition from early successional plants, such as shrubs [56]. RH95 and FHD deficits deepen until at least 6-10 years post-fire (figure 4c,f; figure 5c,f), consistent with delayed tree mortality [52,57] and falling snags [28,58], though GEDI’s sensitivity to measuring snags needs further investigation.

### 4.2 Importance of tracking post-fire structure

Post-fire changes in forest height and complexity may affect aboveground carbon stocks and suitable habitats. In warmer-wetter forests, where severity and burned area are both significantly increasing (figure 2b), RH95 and FHD deficits may translate to reductions in aboveground forest carbon stock. For instance, larger trees store more carbon and individually accumulate carbon faster than smaller trees [15–17]. Higher fire severity can exacerbate reductions in aboveground forest carbon [34,59]. RH95 and FHD deficits may also alter habitat suitability, as encounter rates of some woodpecker species in northwestern US forests vary with height and FHD [60]. Severely burned forests were also less heterogeneous than controls in upper-canopy cover (figure s6b), which could reduce animal diversity [22].

### 4.3 Caveats of optical-based post-fire recovery versus lidar-based

Optical TCC deficits were most similar to those of GEDI CC_full_ in the first 10 years after fire but later followed CC_lower_ (figure 4a,d,e). Definitions alone cannot explain this, because optical TCC is meant to count only trees [44] while GEDI CC also includes shrubs, which would make CC_full_ recover sooner rather than later. Passive optical sensors, such as those used to produce optical TCC [44], capture limited information on canopy layers, so understory regrowth, including shrubs, may appear like canopy recovery [61]. Reflectance can also saturate in dense, closed canopies [62,63]. Nonetheless, products from these sensors remain valuable for characterizing post-fire canopy cover change and relative canopy loss, as in our use of TCCL_rel_. Because TCCL_rel_ is calculated from optical TCC one year before and one year after fire, the early differences in optical TCC deficits among severity classes are partly built in, unlike those in later years and in all GEDI metrics. They are still informative. The independently measured GEDI metrics separate by severity in the same order (figures 3 and s5), which shows that TCCL_rel_ captures real differences in structural loss.

### 4.4 Limitations and future directions

Some limitations remain despite filtering, matching, and standardization. GEDI measurement quality constrains us to slopes <20°. Because regeneration is less favorable on steeper slopes [29,64], our deficit estimates may be smaller than without slope filtering. Our chronosequence is a space-for-time approach that assumes forests burned in different years follow the same recovery trajectory when covarying factors are accounted for. This may not hold as climate changes and wildfires become more severe, particularly given that Californian conifer forests recovered to a lesser extent 15 years after 1997-2007 fires than after 1986-1996 fires [4]. Unburned controls from the same GEDI year account for changes shared by burned and unburned forests, but not for changes in recovery itself. The chronosequence also rests on fewer fires for older years since fire (figure s4). Future studies could develop methods to incorporate steeper slopes and assess how low vegetation and snags early post-fire may influence both GEDI and optical TCC.

Further research can combine long-term, spatially continuous passive optical sensors with vertical structure from lidar, a promising direction [65–67]. Multi-sensor and broad scale information like ours can help benchmark and initialize VDMs [68,69], which simulate size-structured vegetation that competes for light among canopy layers [70,71], so their output can be translated directly into the layered metrics reported here. The same aggregated biomass, leaf area, or canopy cover may emerge from very different forest structures. A model that matches optical or lower-canopy cover could still overestimate the pace of structural and carbon recovery. Demographic models track patch age since disturbance [70,71], so patches can be grouped by years since fire to mirror our chronosequence design, and paired no-fire simulations can provide the true counterfactual for evaluating matched-control approaches. Such comparisons require a lidar-based approach that converts simulated vertical leaf and stem area profiles into gap-probability-based CC (Eq. 1), RH95, and FHD.

## 5. Conclusion

By combining GEDI observations with matched unburned controls across gradients of fire severity and climate, we show contrasting post-fire recovery trajectories across different components of forest structure in California, Oregon, and Washington evergreen forests. Although lower-canopy cover approached levels observed in matched unburned forests within approximately four decades after fire, upper-canopy cover, canopy height, and vertical structural complexity generally remained below their unburned reference levels. Height and vertical-complexity deficits were larger in cooler forests through most of the record, whereas upper-canopy cover deficits were larger in wetter forests during the mid-trajectory (11-25 years). Recovery of lower-canopy cover, or of canopy cover as seen by passive optical sensors, therefore does not mean that taller, structurally complex vegetation has recovered. As wildfire regimes continue to change across western North America, accounting for these contrasting recovery trajectories is critical for evaluating long-term changes in forest structure and the characteristics of future forest landscapes.

## Acknowledgements

We thank Anna I. Spiers and Fabian D. Schneider for their insights and ideas during the formulation of this research. The authors acknowledge funding from NASA GEDI, award number 80NSSC25K0550. V.N.B. acknowledges the usage of Anthropic Claude Opus 5.5 and 5.6 to develop code used for the analysis, to improve readability, and to proofread the manuscript. The original manuscript draft was written by V.N.B. This manuscript has authors at Lawrence Berkeley National Laboratory under Contract No. DE-AC02-05CH11231 with the U.S. Department of Energy. The U.S. Government retains, and the publisher, by accepting the article for publication, acknowledges, that the U.S. Government retains a non-exclusive, paid-up, irrevocable, world-wide license to publish or reproduce the published form of this manuscript, or allow others to do so, for U.S. Government purposes. The authors declare no conflict of interest.

## Data availability statement

The data that support the findings of this study and the code for the matching, analysis, and figures are openly available at the following DOI: 10.5281/zenodo.25706909. The GEDI, MTBS, NLCD, NASADEM, PRISM, and optical TCC inputs are publicly available from their providers [36–39,41,44,45].

## Supplementary Text

### S1. GEDI quality filtering

We filter for high quality shots following a combination of heuristics noted in the GEDI L2 user guide [1,2] and previous studies [3,4]. Specifically, we select shots from power beams, taken at night (solar_elevation < 0) and with leaves on (leaf_off_flag = 0), that have sensitivity ≥ 0.95, release 3 quality flags = 1 (l2a_quality_flag_rel3 and l2b_quality_flag_rel3), less than 150 m difference between the lowest mode elevation and the elevation from the TerraSAR-X add-on for Digital Elevation Measurement (TanDEM-X) included in GEDI, a finite ground return energy (rg), and no degraded pointing or positioning (degrade_flag = 0). Additionally, to avoid ground return bias due to steep slopes [3,5], we only select shots on slopes below 20°, with slope calculated from NASADEM [6]. Because GEDI vertical profiles are resolved in 5 m bins constrained by pulse width [1,7] and partly include the ground signal, as ground and near-ground foliage returns mix in large-footprint lidar [5,8], we combine the 0-5 m and 5-10 m bins into a single lower canopy section (CC_lower_), as in previous studies [3,4].

### S2. Propensity score matching and Mahalanobis distance

To select control shots, we estimate propensity scores by training one logistic regression model per block of Environmental Protection Agency (EPA) Level III ecoregion [9], GEDI observation year, and fire year. Candidate controls for a block are the shots in its ecoregion and GEDI year that were unburned when GEDI observed them. Both burned shots and candidate controls must be evergreen forest in the year before the fire. We then exclude blocks with a low sample size by requiring at least 100 observations of the minority class (burned or unburned), which leaves out 2% of eligible burned shots. The covariates used for both propensity scores and Mahalanobis distance are NASADEM topography (elevation, slope, northness, and eastness), the Parameter-elevation Regressions on Independent Slopes Model (PRISM) normals (1991-2020 means calculated from monthly data) of annual precipitation (PPT) and mean June-August maximum temperature (JJA T_max_) [10], and United States Forest Service science Tree Canopy Cover (TCC) [11] one year before the fire.

After assigning propensity scores to burned and candidate unburned GEDI observations within each block, we caliper potential controls to those with logit propensity scores within 0.2 standard deviations of the burned observation’s logit propensity score, with the standard deviation pooled over the burned and unburned groups of each block [12]. Next we go through the burned observations in random order and match each to the single unused control with the smallest Mahalanobis distance, with randomization for tie breaking. We exclude burned observations that have no unused control left within the caliper (about 1%). Mahalanobis distance is calculated using equation S1:

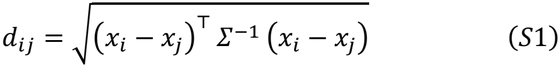

where d_ij_ is the distance between burned shot i and candidate control shot j, x_i_ and x_j_ are the vectors of their covariates, and Σ is the pooled within-group covariance matrix over each block’s burned and candidate control shots.

Each control is used once within a block but can be used again in other blocks, for fires of other years (see Supplementary Text S4 for a reuse sensitivity test). Through this approach, we retain 979,990 matched burned shots (827,339 unique controls) from 1,158 unique wildfires (figure 1c). These counts leave out 38,504 pairs from the year of the fire (Supplementary Text S3). Figure s1 shows the propensity scores before and after matching, and figure s2 the physical distance between burned shots and their controls.

### S3. Standardization, uncertainty, and match quality

Because chronosequences are a space-for-time approach, different combinations of the data (unique groups of years since fire bin and relative tree canopy cover loss (TCCL_rel_) category or climate zone) may vary in their mix of strata, which are climate zones for the severity results and severity categories for the climate zone results. To account for bias from varying stratum composition across years since fire, we weight the mean difference in each stratum by the stratum’s proportion of once-burned forest in the study area, following equation S2:

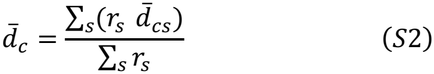

where *d̅_cs_* is the mean difference between burned shots and their controls for pairs in combination c (years since fire bin and climate zone or severity category) and stratum s, *d̅_c_* is the standardized value of *d̅_cs_* for the combination, and *r_s_* is the study area reference proportion for the stratum, i.e. the share of the study area’s once-burned 30 m pixels that fall in it, for fires with a TCCL_rel_ (1986-2023). The shares are 36, 19, 22, and 23% for TCCL_rel_ ≤25%, 25-50%, 50-75%, and >75%, and 23, 38, 16, and 23% for cooler-drier, warmer-drier, cooler-wetter, and warmer-wetter forests.

We use Gaussian kernel density estimators (KDE), and empirical cumulative distribution functions (eCDF) as a quantitative complement, to track the distributions of control and burned shots in the first 5 years post-fire (figures 3 and s5). In both, we weight the shots so that the strata of each combination have the same proportions r_s_. We calculate the two using R statistical software, specifically, the “density” and “stat_ecdf” functions from the “stats” and “ggplot2” packages [13,14]. For the KDE curves, we find the modes and their prominence (i.e. how much a peak stands out from the surrounding curve) using the “find_peaks” and “peak_prominences” functions from Python’s “SciPy” package [15]. To count modes, we only track peaks whose prominence is >5% of the tallest peak, which avoids measuring local maxima from noise.

For post-fire trajectories (figures 4, 5, and s6), we calculate the mean of the burned minus control differences in 5-year bins and incorporate standardization to account for differences in where burned shots were from (climate zone) for severity trajectories and vice versa (Eq. S2). Optical TCC is the value of the shot’s 30 m pixel in the year GEDI observed it, as a fraction. Trajectories start the year after the fire (1-5 to 36-38 years). We leave out year 0 as Monitoring Trends in Burn Severity fire perimeters do not include a fire end date [16]. We assess uncertainty with 95% confidence intervals from 1,000 replicates of cluster-based Poisson bootstrapping (i.e. we assign bootstrap weights by fire ID rather than per shot) and repeat the standardization in every replicate. To compare temperature with precipitation (Results 3.4), we average the deficits (Eq. S2) of each climate zone over the eight years since fire bins, weighting bins equally. We then subtract the average of the two warmer zones from that of the two cooler zones, and the average of the two drier zones from that of the two wetter zones. Repeating this in every bootstrap replicate gives the 95% confidence intervals. RH95 deficits as a percentage of control RH95 are averaged in the same way. To indicate how many fires underpin each combination c, we report the Kish effective sample size [17], accounting for the standardization weights, in figure s4. It equals the number of fires when all of them carry the same weight and is smaller when a few fires carry most of it.

For structural heterogeneity (figure s6), i.e. how the spread of burned shots differs from that of their controls, we compare the within-fire standard deviations of the two (for controls, among those matched to the same fire), so that differences between fires do not count as heterogeneity. For burned and controls separately, we calculate the pooled within-fire variance of every stratum, average these variances over the strata with the weights r_s_ of equation S2, and take the square root. We report burned minus control, with 95% confidence intervals from the same Poisson bootstrap as the mean differences.

To assess match quality, we calculate the standardized mean difference (SMD) for each covariate, accounting for stratum standardization, using equation S3:

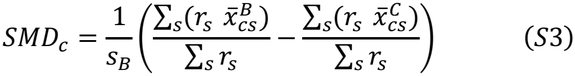

where s_B_ is the standard deviation of the covariate over all eligible burned shots before matching [18], and *x̄**_cs_* is the mean of burned (superscript B) or control (superscript C) shots per stratum (subscript s) within a given combination (subscript c). figure s3 shows the covariate with the largest absolute SMD in each combination. We find all combinations show absolute SMD values below 0.1 (at most 0.09), within the 0.25 guideline for adequate balance [18], so no pairs are excluded.

### S4. Control reuse

We use each control at most once within a block, but the same control can be matched again in other blocks of other fire years, so 15% of the unique control shots appear in two to seven pairs. Pairs that share a control are not independent, which our bootstrap over fires does not account for. To test how sensitive our results are to control reuse, we repeat the analysis in figures 4 and 5 with each control used only once, counting shots on the same 30 m pixel as one control. The 827,339 control shots (25 m diameter) fall on 816,883 pixels (30 m for TCC), of which 683,527 pixels appear in one pair and 133,356 (16%) pixels in more than one. We keep one randomly selected pair per control pixel (816,883 of the 979,990 pairs). We recalculate the mean differences (Eq. S2) and their 95% confidence intervals with the same bootstrap and average them over 1,000 random draws. Across the 384 points in figures 4 and 5, the mean differences change by 0.12 m for RH95 and by less than 0.01 for the other metrics on average, and all of them stay within the 95% confidence intervals of the main analysis. The intervals widen by 3% on average and by at most 19%, and three that narrowly exclude zero then include it. Table s1 gives the largest changes for each metric; most occur at 36-38 years since fire, where few fires contribute (figure s4).

**Table s1.** Largest effects of control reuse on the mean differences (burned minus control) in (a) figure 4 and (b) figure 5. “Reuse” is the main analysis and “no reuse” uses each control once, averaged over 1,000 random draws (Supplementary Text S4). For each metric, we show the point with the largest absolute change in the mean difference and the point with the largest increase in the width of its 95% confidence interval (CI), followed by where each occurs. Values are in the units of the metric, and changes are calculated before rounding.

| **Metric** | **Worst-case change in mean difference (reuse, no reuse)** | **Where (class, years since fire)** | **Worst-case increase in 95% CI width (reuse, no reuse)** | **Where (class, years since fire)** |
|---|---|---|---|---|
| *(a) Severity (TCCL<sub>rel</sub>)* |  |  |  |  |
| CC<sub>full</sub> | 0.009 (−0.115, −0.106) | >75%, 36–38 | 0.012 (0.160, 0.171) | >75%, 36–38 |
| CC<sub>upper</sub> | 0.006 (−0.048, −0.042) | ≤25%, 36–38 | 0.010 (0.127, 0.137) | >75%, 36–38 |
| RH95 (m) | 0.26 (−10.48, −10.22) | >75%, 36–38 | 0.41 (2.93, 3.34) | 25–50%, 36–38 |
| Optical TCC | 0.010 (−0.075, −0.064) | >75%, 26–30 | 0.014 (0.076, 0.090) | 25–50%, 36–38 |
| CC<sub>lower</sub> | 0.010 (0.014, 0.023) | 25–50%, 36–38 | 0.020 (0.107, 0.127) | >75%, 36–38 |
| FHD | −0.026 (−1.001, −1.027) | >75%, 11–15 | 0.019 (0.130, 0.149) | 25–50%, 11–15 |
| *(b) Climate zone* |  |  |  |  |
| CC<sub>full</sub> | 0.036 (−0.094, −0.057) | Cooler-wetter, 36–38 | 0.010 (0.145, 0.156) | Cooler-wetter, 21–25 |
| CC<sub>upper</sub> | 0.019 (−0.126, −0.107) | Cooler-wetter, 36–38 | 0.014 (0.093, 0.107) | Warmer-wetter, 26–30 |
| RH95 (m) | 0.71 (−6.96, −6.25) | Cooler-wetter, 36–38 | 0.51 (3.38, 3.89) | Cooler-wetter, 31–35 |
| Optical TCC | 0.015 (0.030, 0.045) | Cooler-wetter, 36–38 | 0.005 (0.075, 0.080) | Cooler-drier, 36–38 |
| CC<sub>lower</sub> | 0.031 (−0.004, 0.027) | Cooler-wetter, 36–38 | 0.011 (0.085, 0.096) | Warmer-wetter, 36–38 |
| FHD | 0.068 (−0.470, −0.403) | Cooler-wetter, 36–38 | 0.029 (0.486, 0.515) | Cooler-wetter, 21–25 |

**Figure s1.**
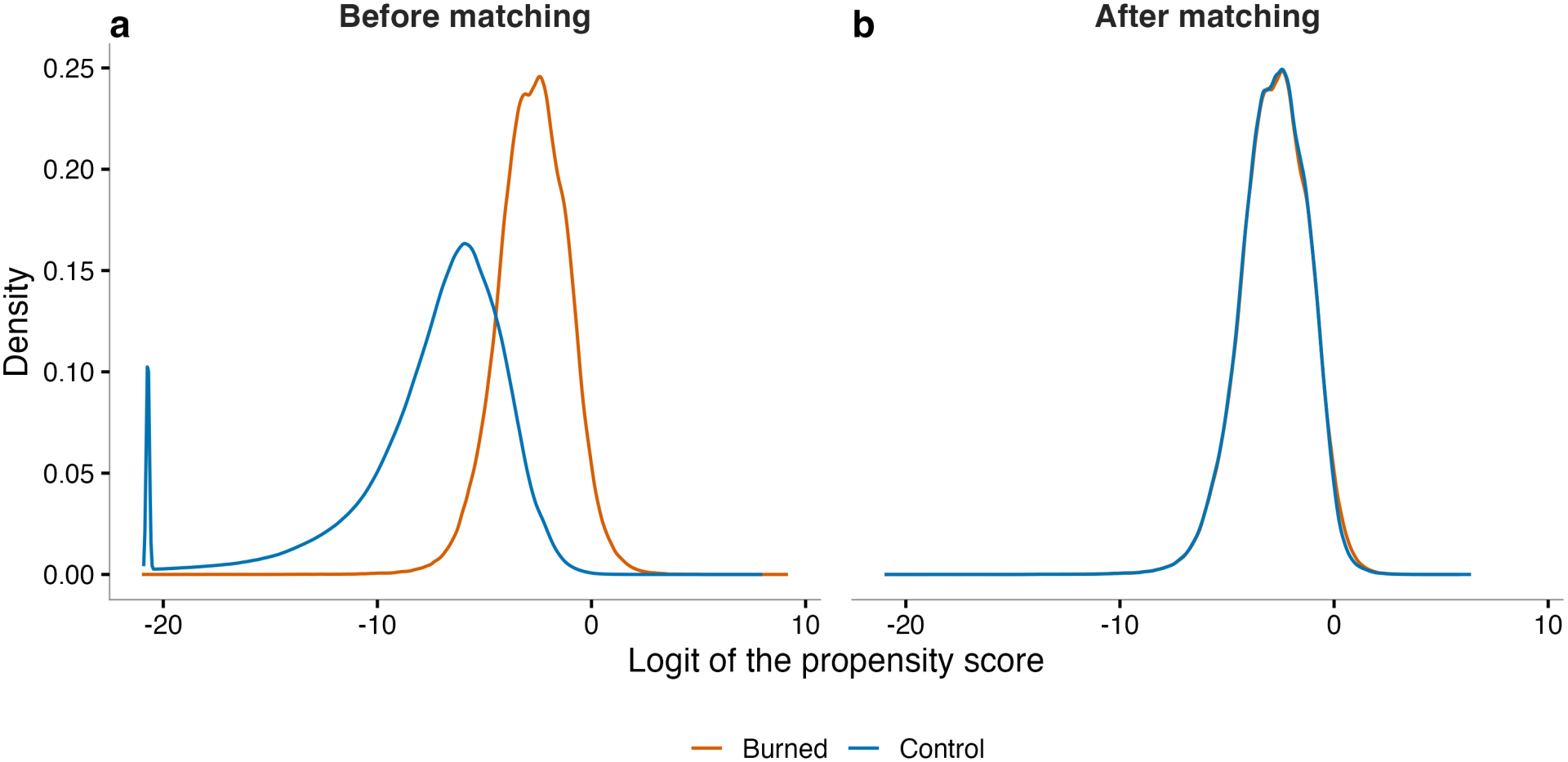
Logit propensity score distributions for burned shots and (a) candidate control shots before matching and (b) matched control shots after matching. Candidates are counted once per block. The spike at −20.7 in (a) is the lower limit set on the propensity scores (10^−9^).

**Figure s2.**
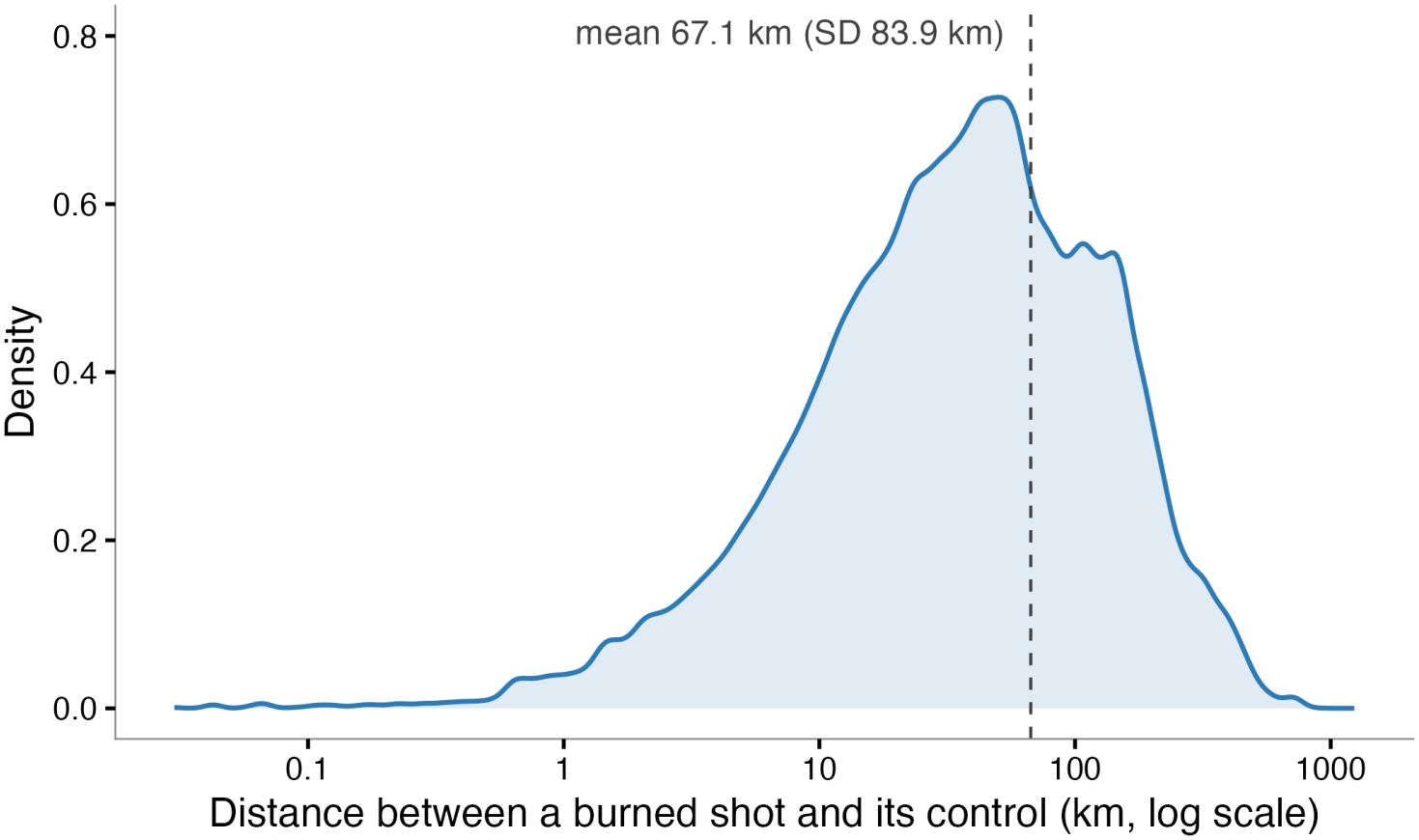
Density curve for the distance between matched burned and control shots, where the x axis is distance in km on a log scale and the y axis is the density. The dashed line is the mean.

**Figure s3.**
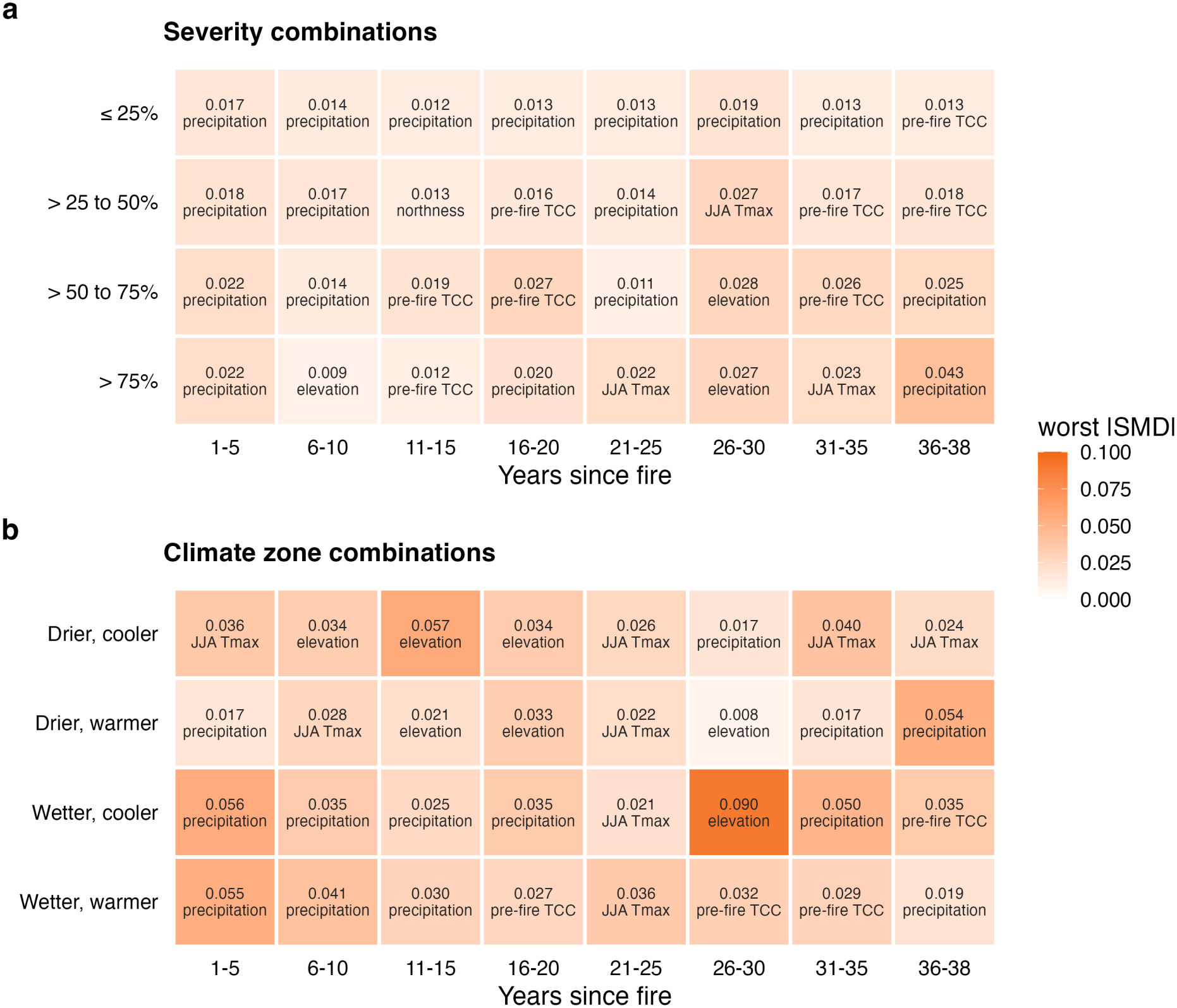
Largest absolute standardized mean difference (SMD) among the covariates for each combination of years since fire bin and (a) severity category or (b) climate zone. Each cell names the covariate with the largest value.

**Figure s4.**
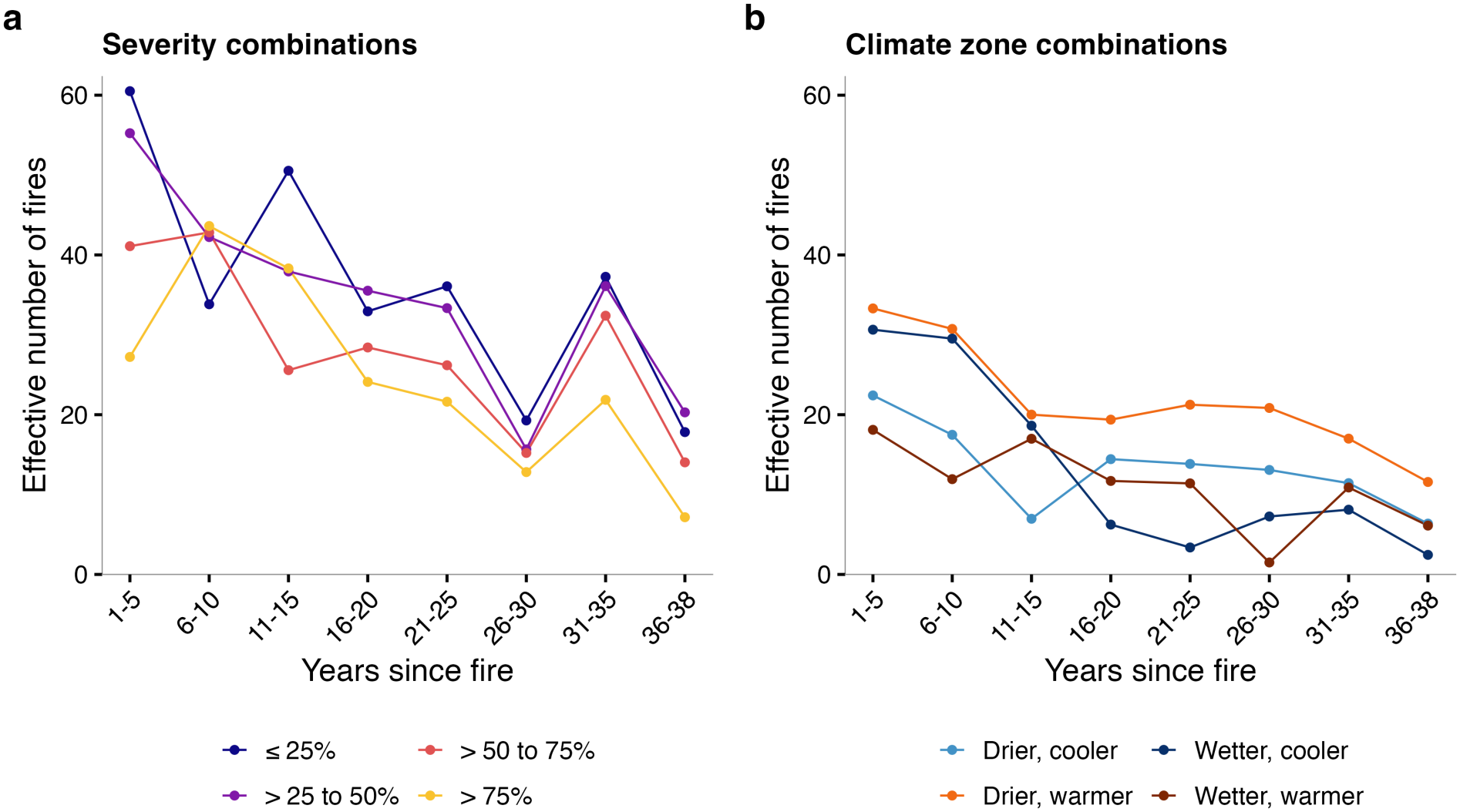
Kish effective number of fires for each combination of years since fire bin and (a) four ordinal TCCL_rel_ severity categories or (b) four bivariate climate zones, accounting for standardization for climate zones in severity curves and severity categories in climate zone curves.

**Figure s5.**
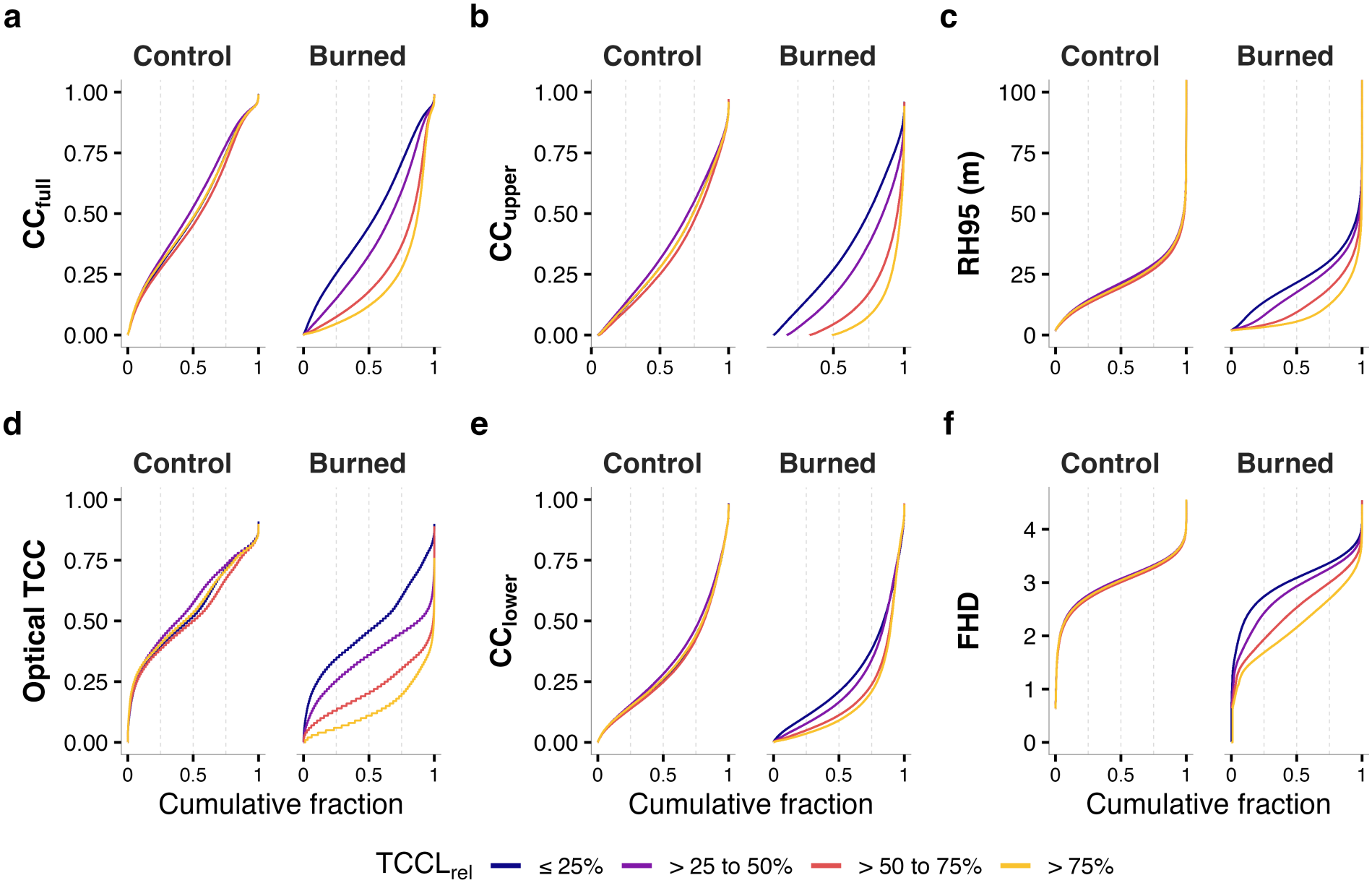
Empirical cumulative distribution functions for control and burned GEDI shots for years since fire 1-5, separated by four ordinal relative tree canopy cover loss (TCCL_rel_) severity categories, for (a) GEDI full vertical cumulative canopy cover (CC_full_), (b) GEDI upper canopy cover (CC_upper_, >10 m), (c) GEDI relative height 95 (RH95), (d) USFS Science optical satellite-based tree canopy cover (optical TCC), (e) GEDI lower canopy cover (CC_lower_, 0-10 m), and (f) GEDI foliage height diversity (FHD). Dashed lines mark the quartiles.

**Figure s6.**
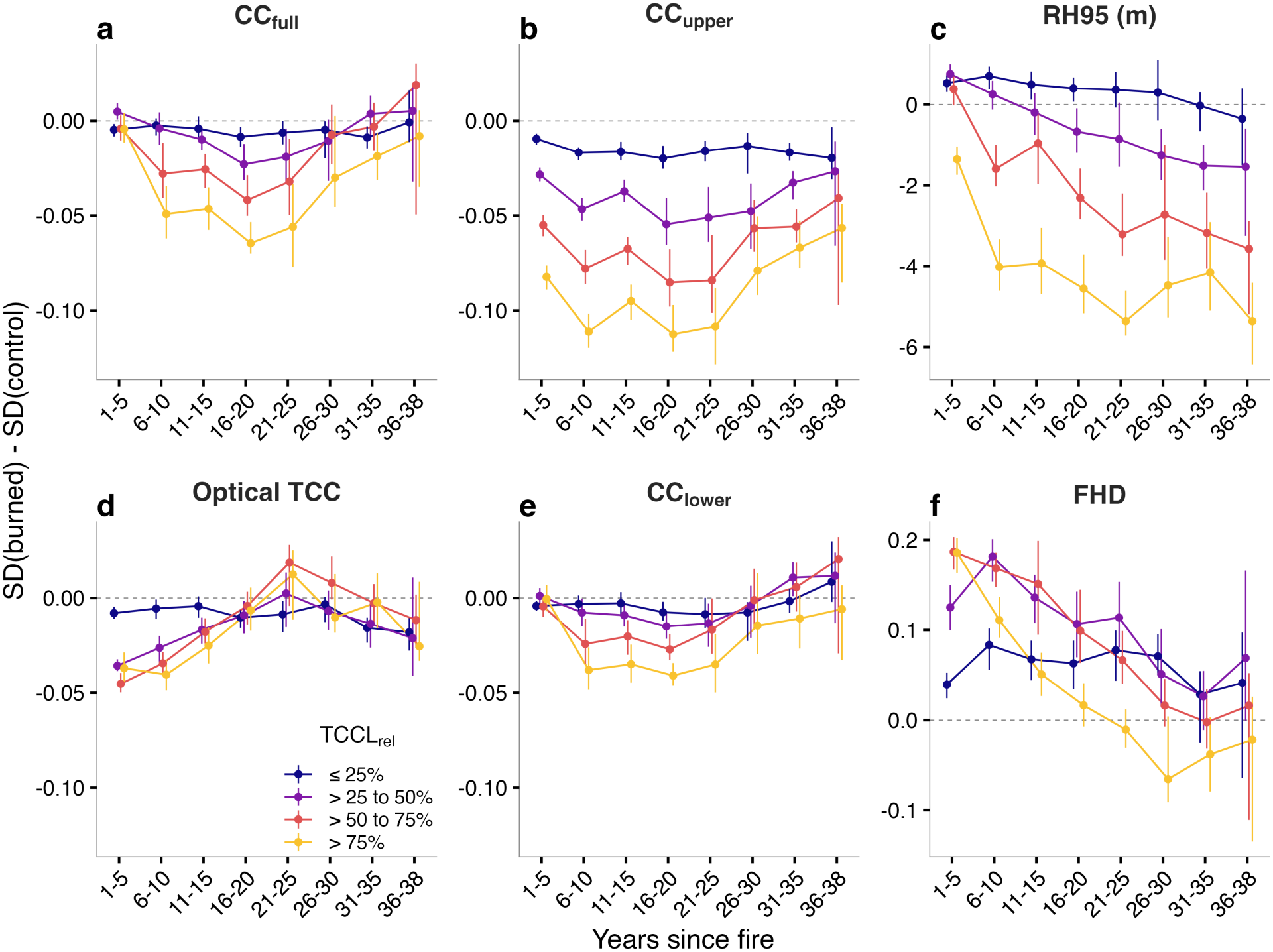
Chronosequence recovery trajectories of structural heterogeneity separated by four ordinal relative tree canopy cover loss (TCCL_rel_) severity categories, where the x axis is years since fire in bins of 5 years, except for 36-38 due to data constraints, for (a) GEDI full vertical cumulative canopy cover (CC_full_), (b) GEDI upper canopy cover (CC_upper_, >10 m), (c) GEDI relative height 95 (RH95), (d) USFS Science optical satellite-based tree canopy cover (optical TCC), (e) GEDI lower canopy cover (CC_lower_, 0-10 m), and (f) GEDI foliage height diversity (FHD). Points represent the difference between burned and control observation standard deviations calculated using pooled within-fire variance for each respectively, with uncertainty estimated using 95% confidence intervals of cluster-based Poisson bootstrap replicates.

## Notes

https://doi.org/10.5281/zenodo.25706909

### Competing Interest Statement

The authors have declared no competing interest.

